# Dispersed transcription initiation occurs within individual promoters

**DOI:** 10.64898/2026.12.18.774012

**Authors:** Oluwadamilola J. Olanrewaju, Mackenzie K. Meyer, Bayley R McDonald, Daniela More, Reginaldo Bastos, Marina A. Savenkova, Lisette A. Maddison, Ashley M. Conard, Sascha H. Duttke

**Author notes:** **Abbreviations**: FR, focus ratio; TF, transcription factor; TSS, transcription start site; UMIs, unique molecular identifiers.

## Abstract

Dispersed transcription initiation is considered the predominant mode of transcription initiation in vertebrates and many other eukaryotes. In contrast to focused initiation, which occurs at a single or a few closely spaced transcription start sites (TSSs), dispersed initiation involves multiple TSSs distributed across a region typically spanning 40-150 nucleotides. However, because dispersed initiation has been characterized primarily in bulk cell populations, it remained unclear whether dispersed initiation reflects a *bona fide* mode of initiation that occurs at individual promoters or instead arises from aggregating distinct, focused initiation events across cells. Here, leveraging haploid cells, diploid F1 hybrids, sex chromosome analysis, and modeling, we demonstrate that dispersed initiation occurs within individual promoter copies. These findings establish dispersed initiation as a genuine mode of transcription initiation.

*We appreciate and invite YOUR critique or feedback on this research -*

## Introduction

Transcription initiation is a key regulatory step in the control of gene expression. Early studies of eukaryotic transcription identified two broad patterns of initiation, now commonly referred to as *focused* and *dispersed* (Fig. 1A; Ghosh et al. 1978; Reynolds et al. 1984; McGrogan et al. 1985; Smale and Kadonaga 2003). Focused transcription initiation occurs at a single transcription start site (TSS) or within a narrow cluster of closely spaced TSSs. Dispersed initiation, by contrast, involves multiple TSSs distributed across a broader region, typically spanning 40–150 nucleotides. These patterns, also described as narrow and broad, represent opposite ends of a continuum, with some promoters exhibiting dispersed initiation alongside one predominant TSS (e.g., Carninci et al. 2006).

**Figure 1:**
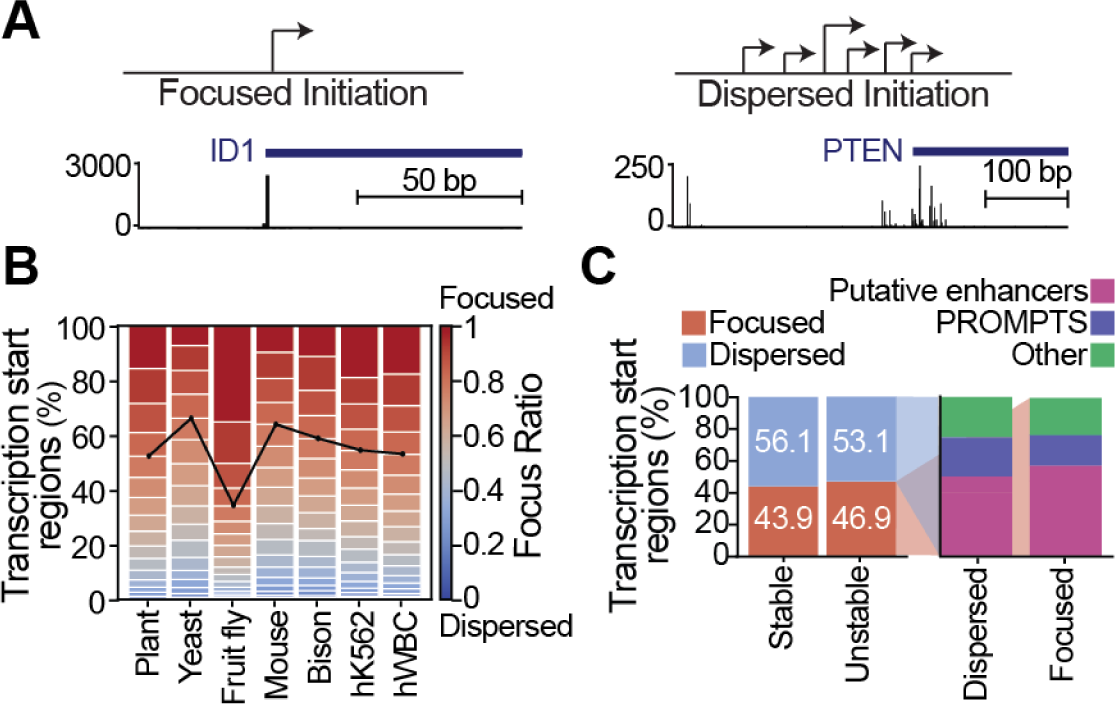
Dispersed transcription initiation is widespread across eukaryotes. (A) Schematic and examples of focused and dispersed initiation. (B) Distribution of Focus Ratio (FR) across promoters and other transcribed elements in the model plant *Arabidopsis thaliana*, yeast, fruit fly, mouse, bison, human K562 cells, and human white blood cells (WBCs). FR values approaching 1 indicate focused initiation, whereas values approaching 0 indicate dispersed initiation. Bars show the percentage of regulatory elements in each FR bin (0.05 increments, color scale, right). The black line shows the percentage of Transcription Start Regions (TSRs) with FR < 0.8 in each species. (C) Dispersed initiation occurs among both stable and unstable TSRs. Left, percentage of stable (n = 19,248) and unstable (n = 37,163) TSRs in human K562 cells that are focused (FR ≥ 0.8) or dispersed (FR < 0.8). Right, genomic annotation of the unstable dispersed and focused TSRs.

Dispersed transcription was originally observed at the promoters of genes involved in the maintenance of cellular functions such as HMG-CoA reductase (Reynolds et al. 1984) and others (McGrogan et al. 1985; Melton et al. 1986). Subsequent studies further reported dispersed initiation as associated with constitutively expressed genes in mammals (Carninci et al. 2006) and fruit flies i.e. (Rach et al. 2009; Hoskins et al. 2011). This contributed to the notion of focused promoters as more associated with highly regulated genes, whereas dispersed promoters tend to support constitutive expression (Juven-Gershon and Kadonaga 2010). This view, however, likely understates the reach of dispersed initiation. Dispersed initiation is widespread, orchestrating transcription of over two-thirds of genes (Carninci et al. 2006; Forrest et al. 2014), many of which are key developmental regulators (Akalin et al. 2009; Lenhard et al. 2012). Dispersed initiation also regulates many genes of considerable biomedical importance, including PTEN and BRCA1, which are implicated in cancer, Tau (Alzheimer’s disease), CFTR (Cystic Fibrosis), or the insulin receptor (Tewari et al. 1989). The biological significance of dispersed initiation thus extends beyond the constitutive expression. Indeed, dispersed initiation is reported to be the predominant mode of transcription initiation in vertebrates (Carninci et al. 2006; Forrest et al. 2014; Haberle and Stark 2018).

Despite its prevalence, a fundamental question remains unresolved: *Is dispersed initiation a bona fide mode of transcription initiation that occurs at individual promoters, or does it emerge from averaging distinct, focused initiation events across a population of cells?* Most insights into dispersed initiation are derived from bulk 5′-end or TSS sequencing techniques, which aggregate the transcriptional output across many cells. This reliance on bulk or population-level data masks the true behavior of individual dispersed promoters. Consequently, it is still unknown whether dispersed initiation is a genuine mode of transcription initiation or merely a population-level artifact resulting from merging focused initiation events from multiple cells. Either mechanism would have distinct have distinct implications for understanding promoter architecture and the regulation of transcription initiation.

Here, we address this fundamental question using complementary experimental and computational approaches, including haploid cells, diploid F1 hybrids, sex chromosome analysis, and modeling. We demonstrate that dispersed initiation is a genuine mode of transcription initiation and an intrinsic property of individual promoters.

## Results and Discussion

### Dispersed initiation is the dominant mode of transcription initiation across eukaryotes

Previous estimates of dispersed initiation have relied largely on steady-state RNA 5′-end sequencing (Carninci et al. 2006; Rach et al. 2009; Hoskins et al. 2011; Forrest et al. 2014), which underrepresents unstable transcripts, including promoter-divergent RNAs (Seila et al. 2008) and enhancer RNAs (Andersson et al. 2014), that constitute a substantial fraction of transcription initiation events in vertebrates. To assess the true prevalence of dispersed initiation, we reanalyzed published nascent TSS datasets, which accurately capture both stable and unstable RNAs, from six eukaryotes: a model plant (*Arabidopsis thaliana;* McDonald et al. 2024b), yeast (Duttke et al. 2022), fruit fly (Delos Santos et al. 2022), mouse (Duttke et al. 2019), Bison (McDonald et al. 2024a), and human (Duttke et al. 2019; Lam et al. 2023).

We quantified initiation patterns at each transcription start region using the Focus Ratio (FR), which measures the fraction of initiation events occurring within ±5 bp of the major TSS relative to all initiation events within the initiation region (Heinz et al. 2010). Regions with an FR ≥0.8 (i.e., at least 80% of initiation events within an 11-bp window centered on the major TSS) were classified as focused, whereas those with an FR below 0.8 were classified as dispersed (Carninci et al. 2006; Haberle et al. 2015). Even at this conservative threshold, dispersed initiation predominated in *Arabidopsis* (52.1%), yeast (65.8%), mouse (63.6%), bison (57.9%), and human (54.1%), but not fruit flies (33.8%; Fig. 1B). Notably, dispersed initiation was predominant at both promoters and regions producing unstable transcripts, including enhancers. Across vertebrate datasets, dispersed initiation accounted for 52.1-56.1% of regions producing stable transcripts and 53.1% of those producing unstable transcripts. Nonvertebrate species were excluded from this comparison because of their limited representation of unstable transcripts (Fig. 1C, McDonald et al. 2024b).

An independent analysis based on the number of distinct TSSs within ±75 bp of the major TSS yielded similar results (Fig. S1A–F). Dispersed initiation was also prevalent at stimulus-responsive loci: 66.4% of responsive loci in stimulated mouse macrophages (Duttke et al. 2019) and 55.9% human white blood cells during COVID-19 infection (Lam et al. 2023) exhibited dispersed initiation (Fig. S1G). Together, these analyses establish dispersed initiation as the predominant pattern of transcription initiation across most eukaryotic species examined, including at both constitutive and stimulus-responsive loci and in initiation regions producing both stable and unstable RNAs.

### Single-cell 5′ RNA sequencing in haploid cells demonstrates dispersed initiation at individual promoters

The prevalence and importance of dispersed initiation prompted us to revisit a long-standing question in eukaryotic gene regulation: Does dispersed initiation reflect the behavior of individual promoters, each initiating from multiple TSSs (Model 1; Fig. 2A), or does it emerge from averaging multiple cells in which each promoter initiates from a single, focused but cell-specific TSS (Model 2)? To distinguish these models, we used human eHAP cells, a fully haploid cell line derived from HAP1, thereby eliminating allelic masking. We confirmed haploidy by flow cytometry (Fig. S2A-C). We then profiled RNA 5′ ends in individual cells using single-cell 5′ RNA sequencing (5′scRNA-seq) and mapped nascent TSSs in bulk using capped small RNA-seq (Duttke et al. 2019; Fig. 2B). Because steady-state RNA 5′ ends can be altered post transcription initiation, including through decapping and recapping (Affymetrix 2009; Otsuka et al. 2009; Core et al. 2014), we next intersected our single cell 5’ RNA-seq data with bulk nascent TSS to reduce false TSSs (Fig. S2D,E). To eliminate potential effects of replicated sister chromatids, we restricted our primary analysis to G1-phase cells, which carry a single copy of each promoter. This yielded 12,989 promoters, of which 414 met a stringent coverage threshold of at least 10 unique molecular identifiers (UMIs) in at least 10 cells (Fig. S2F,G). Critically, these promoters spanned the full range of initiation patterns, from focused to highly dispersed (Fig. 2C).

**Figure 2:**
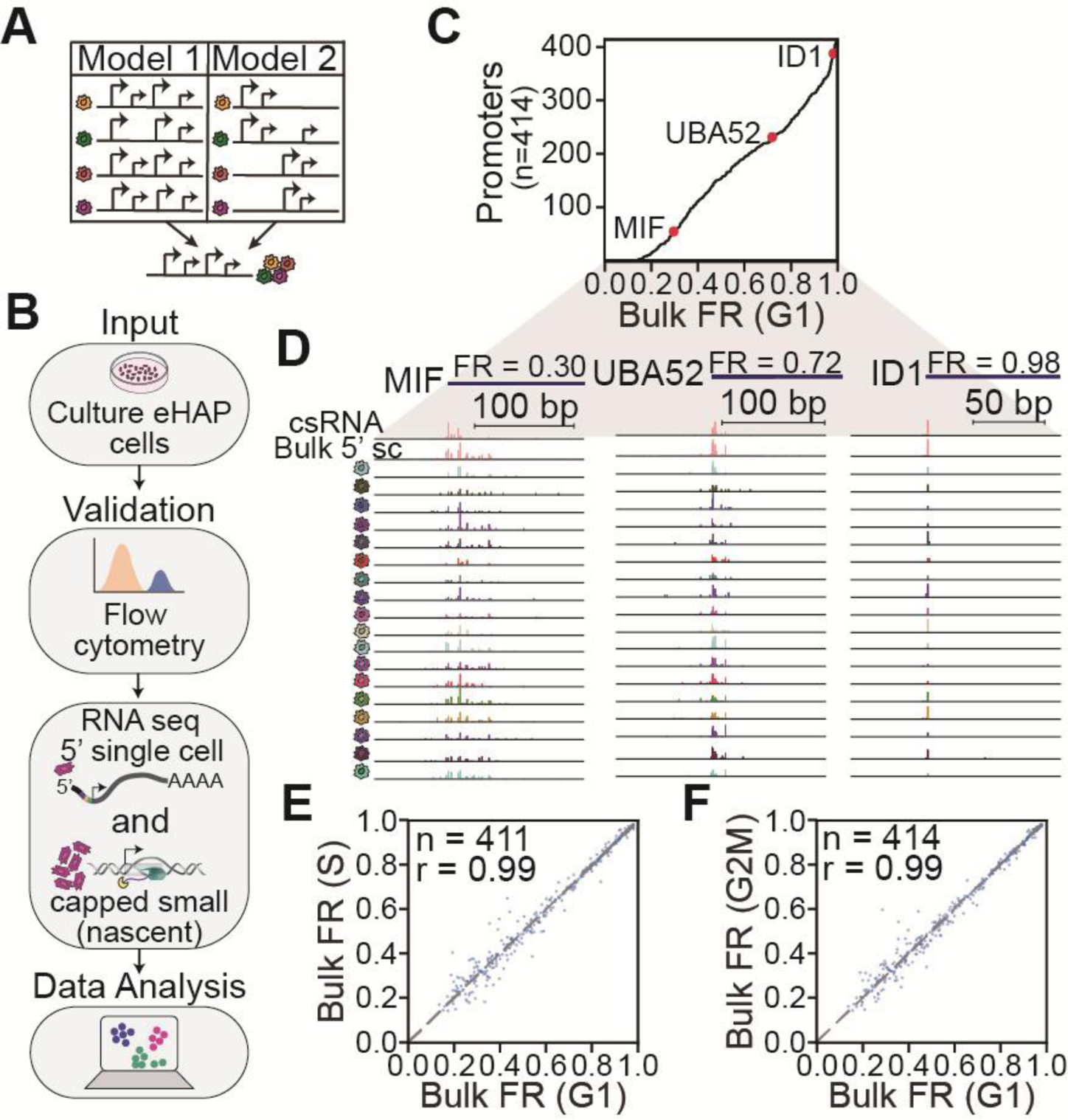
Single-cell 5′ RNA sequencing in haploid cells demonstrates dispersed initiation at individual promoters. (A) Models for the origin of bulk dispersed initiation profiles. In Model 1 (genuine intrinsic dispersion), individual cells use multiple TSSs within an individual promoter. In Model 2 (cell-to-cell heterogeneity), individual cells use focused or more limited sets of TSSs at different positions, producing a dispersed profile when cells are pooled. Colored symbols represent individual cells. (B) Schematic of the experimental workflow. (C) Cumulative distribution of bulk FR in G1 cells for the 414 promoters retained after filtering for promoters with ≥10 UMIs in ≥10 cells. (D) Genome browser shot shows three promoters with tracks for the bulk capped small (cs)RNA-seq, pseudo-bulk 5′ single cell (sc)RNA-seq, and individual-cell 5′scRNA-seq profiles. Each individual-cell track represents one cell, with different colors indicating separate cells, revealing that dispersed initiation can occur on the single-promoter level. (E,F) Comparison of promoter focused ratios (FR) between G1- and S-phase cells (E) and G1- and G2/M-phase cells (F), indicating that initiation patterns are largely maintained across cell-cycle phases.

As expected, at focused promoters, individual-cell initiation profiles closely resembled the corresponding pseudo-bulk profiles. Importantly, however, the same was true for dispersed promoters: individual cells retained the multiple-TSS patterns observed in pseudo-bulk 5′scRNA-seq and bulk csRNA-seq data within individual cells. This held across degrees of dispersion, as exemplified by the promoters of *MIF* (FR = 0.30), *HSPE1* (FR = 0.52), and *UBA52* (FR = 0.72; Fig. 2D, Fig. S2H). These results indicate that dispersed initiation is observed at individual promoters rather than arising solely from averaging multiple focused initiation events.

Most human cells are diploid, and DNA replication increases the number of promoter copies during S phase. We therefore asked whether initiation patterns changed among G1-, S-, and G2/M-phase in eHAP cells. Correlating each promoter’s average focus ratio revealed initiation patterns were highly concordant across cell-cycle phases if continuously expressed (Fig. 2E,F). As such, promoter initiation profiles are largely maintained following DNA replication. Moreover, these results suggest dispersed initiation as a *bona fide* mode of transcription initiation at individual promoters, independent of whether a promoter is present in one or two copies.

### Allele-specific and sex chromosome profiling support bona fide dispersed initiation in diploid cells

Although haploid cells provide a powerful system to unambiguously study dispersed initiation at individual promoters, most eukaryotic cells are diploid. In diploid cells, unambiguously assigning transcription initiation events to individual alleles of a promoter is challenging. To determine whether dispersed initiation reflects the behavior of individual alleles or arises from differences between alleles or cells, we generated F1 hybrid mice by crossing C57BL/6J females with SPRET/EiJ males, two strains that differ by approximately 35 million single nucleotide polymorphisms (SNPs) and insertions/deletions (InDel; Keane et al. 2011). We then differentiated primary bone marrow cells from these hybrids into bone marrow-derived macrophages (BMDMs) and performed 5′scRNA-seq and bulk capped small RNA-seq in parallel (Fig. 3A).

**Figure 3:**
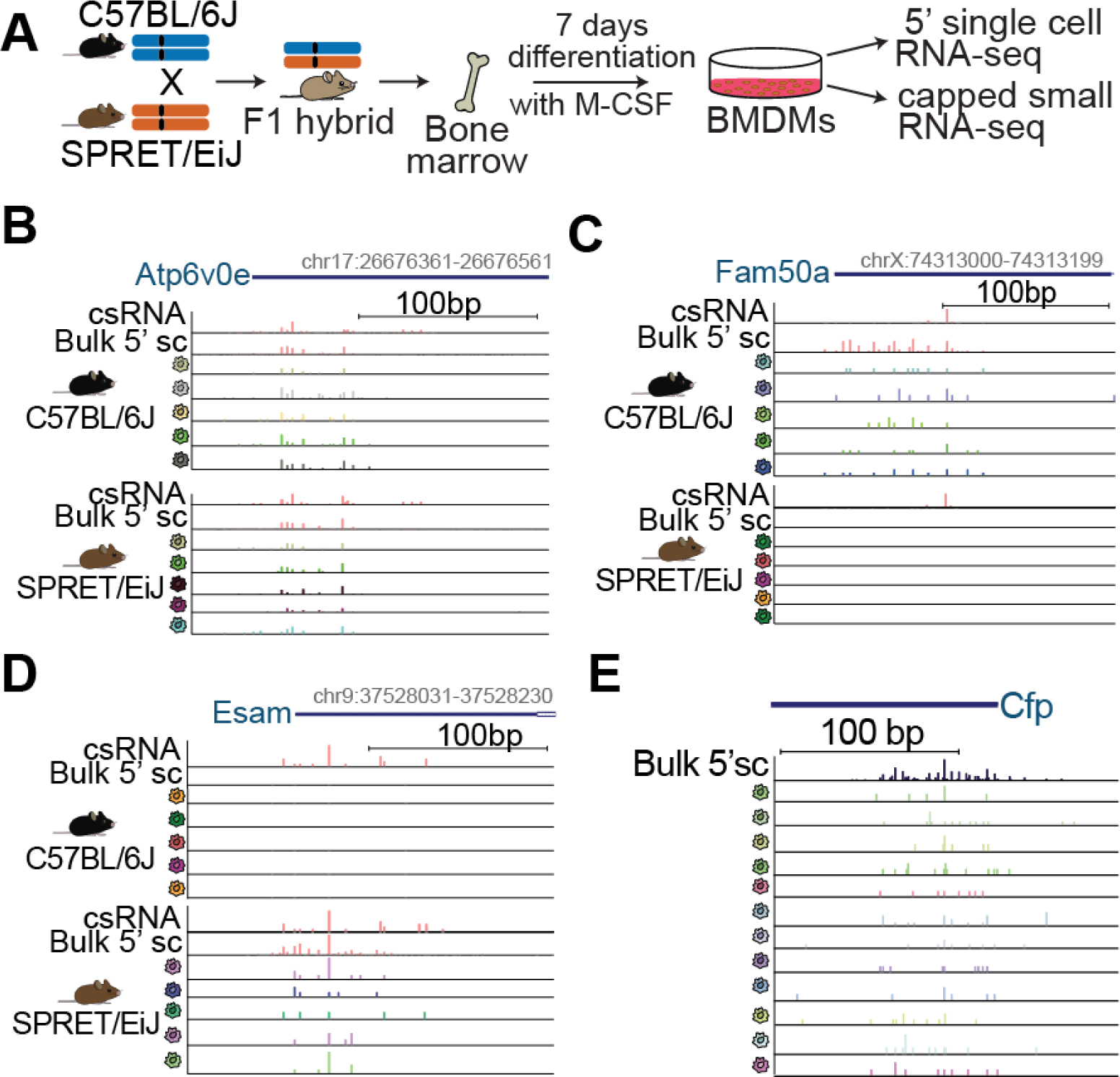
Dispersed initiation occurs within individual promoters in diploid cells. (A) Generation and analysis of C57BL/6J × SPRET/EiJ F1 hybrid bone marrow-derived macrophages (BMDMs). Transcription initiation was profiled by 5′ single-cell RNA-seq and capped small RNA-seq. (B–D) Allele-specific assignment of TSSs using genetic variation between the C57BL/6J and SPRET/EiJ strains. Genome browser views show allele-resolved initiation at a region active on both alleles (B), only the C57BL/6J allele (C), or only the SPRET/EiJ allele (D). (E) Bulk RNA 5′-end signal and individual-cell initiation profiles at the X-linked gene *Cfp*, providing independent evidence of dispersed initiation at an individual (hemizygous) promoter in diploid in male mouse peripheral blood mononuclear cells (PBMCs).

The extensive genetic variation between the parental strains allowed us to identify high-confidence allele-resolved promoters (Link et al. 2018). As in our haploid-cell analysis, we restricted 5′scRNA-seq to G1-phase cells and required each allele to have at least 10 UMIs in at least 10 cells. In addition, we required allele-assigned 5′ ends to overlap TSSs independently identified by bulk cap small RNA-seq at nucleotide resolution, reducing the contribution of 5′ ends generated after transcription initiation. These criteria yielded 554 promoters suitable for high-confidence allele-specific analysis across three biological replicates (Fig. S3A-E). Analysis of the two alleles independently revealed dispersed initiation within individual alleles in diploid cells (Fig. 3B-D). Thus, dispersed initiation at individual promoter copies is not restricted to haploid cells but also occurs in diploid primary cells.

As a third independent approach, we then analyzed publicly available 5′ single-cell RNA sequencing data from male mouse peripheral blood mononuclear cells (PBMCs, obtained from the 10x Genomics dataset repository (https://www.10xgenomics.com/datasets/pbm-cs-from-bal-bc-mice-5-gene-expression-1-standard-3-0-0)). Restricting our analysis to the naturally hemizygous non-pseudoautosomal X and Y chromosome regions in these male primary cells, we observed the same phenomenon. Here, too, individual cells showed dispersed initiation profiles at individual promoters (Fig. 3E). Because the X and Y chromosomes contain only 2.73% and 0.12% of promoters, respectively (Fig. S3G), and no matched nascent TSS data were available to exclude post-initiation 5′ ends, this analysis was necessarily more limited. Consequently, we only identified 15 promoters total meeting a threshold of at least five UMIs per cell in G1-phase cells (Fig. S3H). However, despite these limitations, this independent analysis provided further support for dispersed initiation at individual promoter copies in diploid cells.

### Genuine dispersed initiation as the predominant mode of transcription initiation

Our analyses of haploid cells, allele-resolved promoters in diploid cells, and naturally hemizygous sex chromosome regions provide three independent lines of evidence that dispersed initiation occurs within individual promoters, with multiple TSSs used by each promoter copy (Model 1). However, dispersed initiation within individual promoters and dispersed initiation arising from cell-to-cell differences in focused TSS usage (Model 2) may represent opposite ends of a continuum, with some promoters exhibiting a mixture of both patterns. The inherently variable coverage of single 5′ scRNA-seq further limits our ability to directly distinguish these mechanisms across individual promoters, hindering their broader quantitative assessment. We therefore sought to estimate the relative contribution of these distinct mechanisms across dispersed promoters.

To do so, we developed a simulation-based approach using idealized promoters representing both models and spanning a range of initiation patterns from highly focused to broadly dispersed. For each promoter, we simulated individual-cell initiation profiles and then shuffled UMIs between cells while preserving both the total UMI count per cell and the total count at each TSS position (Fig. 4A). Shuffling would have little effect on promoters in which multiple TSSs are used within individual promoters, because their dispersed profiles would be retained. In contrast, shuffling would disrupt the distinct or multiple focused initiation patterns if individual promoters in different cells use different TSSs (Model 2), progressively eliminating the cell-specific patterns that give rise to the pooled dispersed profile. We quantified this effect using the Earth Mover’s Distance (EMD) between each cell’s TSS distribution and the corresponding pseudo-bulk profile, relative to the shuffled distributions. Plotting the resulting EMD scores against the bulk Focus Ratio (FR) clearly separated the two Models (Fig. 4B). As such, our approach not only can discern Model 1 and Model 2 promoters, but also rank them across a continuum.

**Figure 4:**
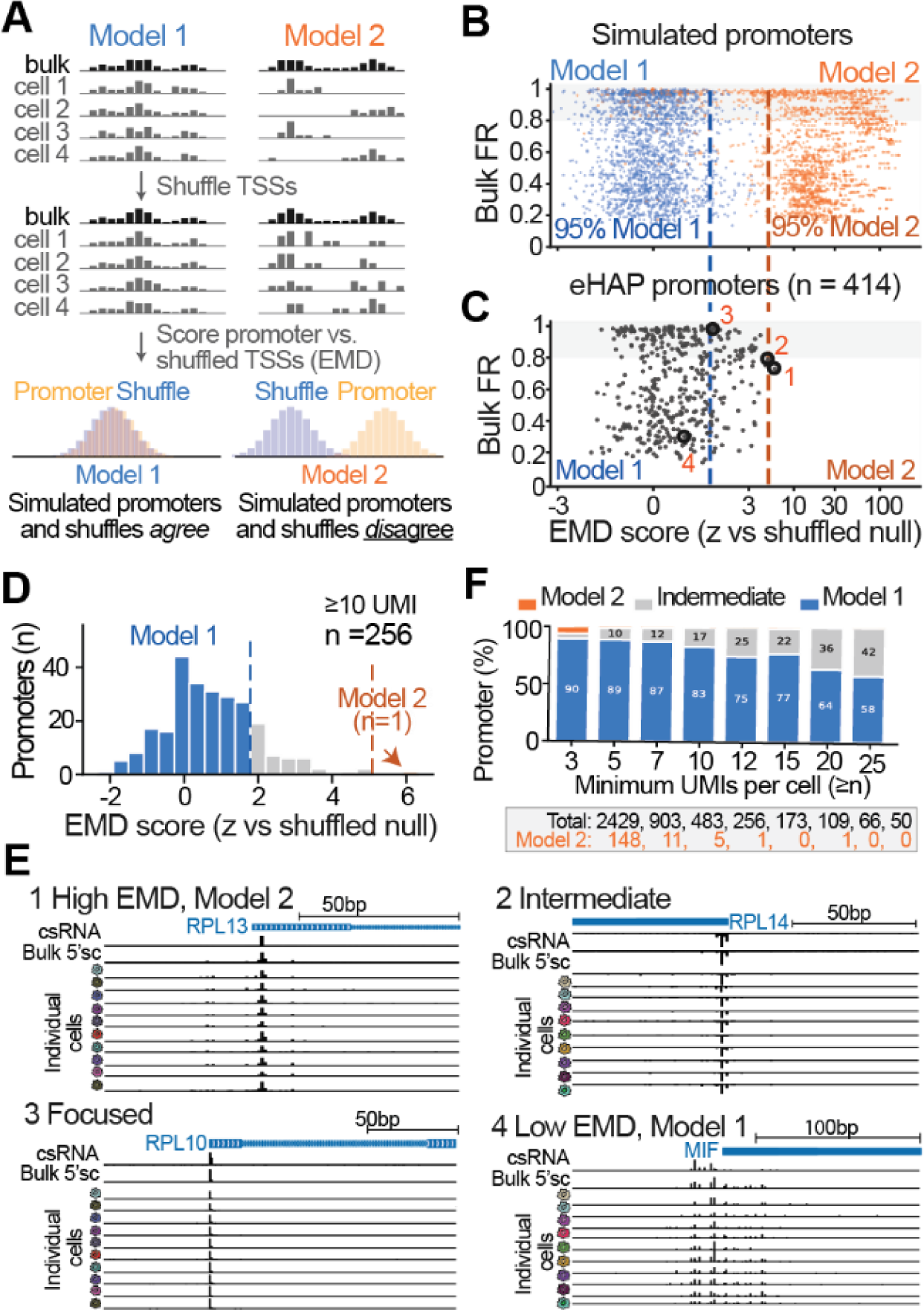
Most individual dispersed promoters initiate true dispersed initiation. (A) Schematic of the simulation-based classification approach. UMIs are shuffled between cells while preserving the total UMI count per cell and the total count at each TSS position. The Earth Mover’s Distance (EMD) between the individual-cell and bulk initiation profiles is then compared with the scores from the shuffles; a Model 1 score falls within the shuffled scores, and a Model 2 score falls outside them. (B) Classification of the simulated promoters. Dashed lines represent 95% of simulated Model 1 datasets to the left of the blue line and 95% of simulated Model 2 datasets to the right of the orange line. Grey band represents focused promoters (bulk FR > 0.8). (C) Real eHAP promoter classification (n = 414) on the same axes as B and with the same cut-offs. Promoters left of the blue line are Model 1, promoters right of the orange line are Model 2, and promoters between the lines are inconclusive. (D) Distribution of the EMD scores of the 256 real dispersed promoters. (E) Genome-browser views of four example promoters marked in C. (F) Classification of dispersed promoters at minimum thresholds of 3 to 25 UMIs per cell. Cut-offs were recomputed at each threshold. Total, dispersed promoters at that threshold. Panels B to D use 10 UMIs per cell.

We next applied this framework to the 414 promoters identified in eHAP cells. Using the distributions of simulated promoters representing each mechanism to define classification thresholds, we classified real promoters as exhibiting genuine dispersed initiation within individual cells (Model 1), an intermediate pattern, or dispersed initiation arising from cell-to-cell differences in focused TSS usage (Model 2; Fig. 4C). Notably, 212 of 256 dispersed promoters (82.8%) were classified as Model 1, 43 (16.8%) as intermediate, and only one (0.4%) approached the range expected for Model 2 (Fig. 4C-E, Fig.S4A). The same overall pattern was observed for allele-resolved promoters from mouse BMDMs (Fig. S4).

As an independent approach, we further examined TSS linkage within individual promoters. Consistent with genuine dispersed initiation, linkage was generally weak and largely restricted to initiation sites within 3 bp, supporting Model 1 (Fig. S5). Together, these results indicate that dispersed initiation predominantly occurs within individual promoter copies rather than arising from differences in TSS usage between cells.

One limitation of our analysis was its constraint to the promoters confidently captured by 5’scRNA-seq (UMI > 10), limiting analysis depth. To address this limitation and assess the robustness of this conclusion across promoters with different single-cell coverage, we repeated the classification using minimum thresholds ranging from 3 to 25 UMIs per cell. This analysis included between 2,429 and 50 dispersed promoters, respectively, with classification thresholds recalculated at each coverage level. Across all thresholds, genuine dispersed initiation within individual promoters (Model 1) remained the predominant pattern, followed by intermediate, whereas Model 2 promoters were largely absent (Fig. 4F). Thus, the predominance of genuine dispersed initiation was not restricted to the high-coverage promoters. Together, these analyses establish dispersed initiation within individual promoter copies (Model 1) as the predominant mechanism underlying dispersed transcription initiation in humans and mice.

### Dispersed initiation is a genuine mode of transcription initiation

Since its first descriptions at the SV40 late promoter (Ghosh et al. 1978) and the mammalian HMG-CoA reductase promoter (Reynolds et al. 1984; McGrogan et al. 1985), genome-wide studies have established that dispersed initiation is widespread in eukaryotes and more prevalent than focused initiation (Carninci et al. 2006; Forrest et al. 2014). Nevertheless, the study of promoter function and our understanding of promoter architecture have continued to be shaped largely by the focused promoter, exemplified by TATA box and Initiator elements that position RNA polymerase II at a defined nucleotide. Dispersed promoters have often been considered a distinct class (Juven-Gershon and Kadonaga 2010; Haberle and Stark 2018), associated primarily with constitutively expressed genes and lacking strong canonical core promoter elements. Despite decades of observations, however, whether dispersed initiation is a genuine mode of transcription initiation occurring within individual promoter copies, rather than an artifact of population averaging, has remained unresolved. Our findings provide this important clarification: Dispersed initiation is not an artifact of cell population averaging but occurs within individual promoters. Together with its prevalence across the eukaryotic species examined, this establishes dispersed initiation as a genuine and predominant mode of transcription initiation. These findings suggest that we should reconsider what constitutes a “typical promoter.” Rather than treating focused initiation as the default, as is often done in textbooks, dispersed initiation may be the more representative mode of eukaryotic promoter function.

Why dispersed initiation has received comparatively less attention, despite its long history and prevalence, remains an interesting question. One explanation is methodological: approaches for dissecting promoter function have often relied on in vitro transcription systems or plasmid-based reporter assays, in which promoter activity is commonly evaluated by the strength or position of a predominant TSS (Kadonaga 2019; Roeder 2019). Such approaches may not fully capture the initiation patterns of endogenous promoters in their native chromatin context (e.g., Guzman et al. 2023). Another possibility is that dispersed initiation reflects the combined contributions of multiple regulatory factors. In this case, perturbing individual factors may have limited or more difficult to interpret effects on the overall initiation profile, making the underlying regulatory logic more difficult to resolve than at promoters dominated by a single core promoter element, such as the TATA box.

Our results establish the prevalence of dispersed initiation and narrow down potential underlying mechanisms. However, the molecular basis of dispersed initiation remains incompletely understood. It is conceivable that sequence-specific transcription factors (TFs) orchestrate dispersed initiation by recruiting the RNA polymerase II preinitiation complex to broader promoter regions, within which distributed sequence features, including Initiator-like sequences, influence the precise positions of initiation (He and Danko 2024). In support of this possibility, some sequence-specific TF binding sites have been shown to autonomously recruit RNA polymerase II (Zhang et al. 2013; Duttke et al. 2024). Moreover, the dynamic binding and dissociation of TFs may generate different regulatory configurations at the same promoter, potentially contributing to variation in TSS selection (Wagh et al. 2023). TSS usage at dispersed promoters has also been shown to track the position of the +1 nucleosome rather than a fixed core promoter motif, implicating chromatin in shaping initiation patterns (Rach et al. 2009; Haberle et al. 2014). Together, these observations point to potential roles for sequence-specific TFs, local DNA sequence, and chromatin in determining where dispersed transcription initiates. How these features cooperate to establish the distribution of TSSs at individual promoters remains an important question.

Dispersed initiation also need not represent imprecise or unregulated transcription. At a given promoter, initiation profiles were largely consistent across individual cells in our analyses. Moreover, TSS usage at dispersed promoters can coordinately change during development (Haberle et al. 2014) and many key developmental regulators initiate from broad CpG-island promoters (Lenhard et al. 2012). The different transcripts with slightly distinct 5′ UTRs resulting from dispersed initiation can further alter translational output (Arribere and Gilbert 2013; Policastro and Zentner 2021; Surani et al. 2022). Thus, dispersed initiation may provide a means of generating transcript diversity, modulating translation, and tuning transcription initiation.

The central question now shifts. It is no longer whether dispersed initiation is real, but what mechanisms are underlying dispersed initiation, how TSS selection is regulated, and when differences in TSS usage produce functional consequences will be important for understanding how regulatory information is encoded in DNA and interpreted by the transcription machinery, and how and how these processes contribute to development and disease.

## Data Access

All sequencing data generated in this study have been submitted to the NCBI Gene Expression Omnibus (GEO; https://www.ncbi.nlm.nih.gov/geo/) under accession number GSE359573 (capped small RNA-seq) and GSM10285840-44 for 5’ scRNA-seq.

## Acknowledgements

We thank members of the Duttke lab for critical reading of the manuscript. This work was partially supported by WSU startup funds and a CVM Intramural Grant to S.H.D. S.H.D is a Microsoft Research Fellow. R.G.B is supported by the project USDA-ARS CRIS# 2090-32000-044-000-D. This publication includes data generated at the UC San Diego IGM Genomics Center utilizing an Illumina NovaSeq X Plus that was purchased with funding from a National Institutes of Health SIG grant (#S10 OD026929). Single cell RNA-seq library preparation was performed by the Gene Editing Reagent Core, which has been previously supported by the WSU Center for Reproductive Biology and is currently supported by the College of Veterinary Medicine at WSU as a service center.

Author contributions: O.J.O. and S.H.D. designed the study, O.J.O., M.L.M., M.S., and L.A.M. performed the experiments, D.M., and R.B. performed flow cytometry, O.J.O., B.R.M., A.M.C., and S.H.D. performed the data analysis, S.H.D. wrote the manuscript. All authors edited and approved the final manuscript.

## Footnotes

[Supplemental material is available for this article.]

## Methods

### Experimental Models and Cell Culture

#### eHAP and HEK293T Cell Culture

The engineered haploid (eHAP) cell line (Quality-Controlled Fully Haploid Engineered Wildtype, Catalogue ID c669) was purchased from Horizon Discovery. eHAP cells were cultured in Iscove’s Modified Dulbecco’s Medium (IMDM) supplemented with 10% Fetal Bovine Serum (FBS) and 1% Penicillin-Streptomycin. HEK293T cells were cultured in Dulbecco’s Modified Eagle Medium (DMEM) (HyClone; Cat# 16777-129) supplemented with 10% FBS and 1% Penicillin-Streptomycin. Both cell lines were maintained in a humidified incubator at 37°C with 5% CO₂ and were routinely passaged every 2 to 3 days. For 5’ single-cell RNA sequencing (5’ scRNA-seq) and capped small RNA sequencing (csRNA-seq), eHAP cells (harvested at passage 4) were prepared by first aspirating the culture media and washing the dish with 5 mL of PBS. Cells were detached using 2 mL of trypsin and incubated at 37°C for approximately 5 minutes. The trypsin was neutralized by adding 8 mL of complete culture media, and the cell suspension was collected into a 15 mL conical tube. The cells were then centrifuged at 300 x g for 3 minutes at 4°C. Following the aspiration of the supernatant, the cell pellet was gently resuspended in 1 mL of ice-cold PBS supplemented with 0.04% BSA. Resuspension was performed using wide-bore pipette tips to ensure thorough mixing while minimizing shear stress, and all subsequent steps were kept on ice. The suspension was filtered through a 40 µm cell strainer (pre-rinsed with 1 mL of PBS) into a new tube. Cell counting and viability were assessed in duplicate using trypan blue dye exclusion. For 5’ scRNA-seq library preparation, 30,000 cells were aliquoted at a concentration of 1,000 cells/µL, with a target capture of 10,000 cells. For csRNA-seq library preparation, the remaining cells were centrifuged at 300 x g for 3 minutes at 4°C, washed with 1 mL of cold PBS, and centrifuged again at 300 x g for 3 minutes at 4°C. The final pellet was resuspended in 200 µL PBS, 750 µL Trizol LS was added, and subsequently RNA extraction and csRNA-seq library preparation was done.

#### Mouse Breeding and F1 Hybrid Generation

Wild-type C57BL/6J (Stock #000664) and SPRET/EiJ (Stock #001146) mice were utilized for a custom breeding project conducted at The Jackson Laboratory. Specifically, C57BL/6J females were crossed with SPRET/EiJ males to generate C57BL/6J x SPRET/EiJ F1 hybrid mice (Strain #JR:420778). For this study, three F1 hybrid male mice were utilized: two at 6 weeks of age (Mouse IDs 1 and 2) and one at 7 weeks of age (Mouse ID 3).

Tissue collection was performed by JAX Necropsy & Pathology services. Following euthanasia via CO₂ asphyxiation, intact femurs and tibias (one pair of each per mouse) were harvested. To maintain cell viability for downstream processing, the isolated bones were immediately placed in 1.8 mL cryovials containing Phosphate-Buffered Saline (PBS) supplemented with FBS and shipped fresh on wet ice.

#### BMDM Isolation and Differentiation

Bone marrow-derived macrophages (BMDMs) were isolated and differentiated as described (Link et al. 2018) with the following modifications. Intact femurs and tibias were cleaned of residual muscle tissue, washed in 70% ethanol, and rinsed twice with PBS. The epiphyses were removed, and the bone marrow cavity was flushed with ice-cold PBS using a 10 mL syringe attached to a 30-gauge needle. To maximize cellular yield, marrow flushed from both the femurs and tibias of each individual mouse was pooled. The cell suspension was passed through a 23-gauge needle five times to dissociate clumps, followed by centrifugation at 300 x g for 10 mins at 4°C. Red blood cell (RBC) lysis was performed by resuspending the cell pellet in 1 mL of RBC lysis buffer for 3 minutes at room temperature. Lysis was stopped by adding 9ml room-temperature DMEM, diluting the buffer to 10% of its starting concentration. The cells were passed through a 40 µm cell strainer to remove bone fragments and debris. Additional media was added up to 50 mL and the cells were pelleted once more by centrifuging at 300 x g for 10 minutes. The final pellet was resuspended in 1 mL of fully supplemented, warm Macrophage Culture Media.

For macrophage differentiation, isolated bone marrow cells were plated in Macrophage Culture Media consisting of DMEM (High Glucose) supplemented with 20% FBS, 1% Penicillin-Streptomycin, 1% Glutamine, 1% Fungizone, and 10 ng/mL M-CSF and incubated in a humidified incubator at 37°C with 5% CO₂. On day 4, the cells were fed with fresh warm macrophage culture media supplemented with 16.7 ng/ml M-CSF. On day 7 of culture, a partial media change was performed by replacing 3 mL of the old media with 3 mL of fresh media containing 16.7 ng/mL M-CSF. An additional partial media change (2 mL) was performed on day 10.

BMDMs were harvested on day 13 of differentiation. To halt active cellular processes and prevent the induction of stress-response genes, harvesting was performed under strictly cold conditions. Cells were first washed with room-temperature 1X PBS (without Ca²⁺ and Mg²⁺) to remove residual serum, followed by incubation in an ice-cold Detachment Buffer (1X PBS with 2 mM EDTA) on ice for 20 minutes. Once rounded, cells were gently dislodged by pipetting and the EDTA was quenched using an equal volume of cold PBS containing 0.04% BSA. The suspension was centrifuged at 300 x g for 5 minutes at 4°C, and the resulting pellet was gently resuspended in 1 mL of ice-cold Resuspension Buffer (PBS + 0.04% BSA) using wide-bore pipette tips to minimize shear during resuspension. The cell suspension was filtered through a 70 µm strainer (pre-rinsed with 1 ml PBS) and counted using trypan blue viability dye. For 5’ single-cell RNA sequencing (5’ scRNA-seq) library preparation, 30,000 cells were aliquoted at a concentration of 1,000 cells/µL. The remaining cells were processed for capped small RNA-seq (csRNA-seq) by centrifuging the suspension at 300 x g at 4°C for 3 minutes, washing with PBS, and centrifuging again at 300 x g for 3 minutes at 4°C. The final pellet was resuspended in 200 µL PBS, 750 µL Trizol LS was added, and subsequently RNA extraction and csRNA-seq library preparation was done.

### Flow Cytometry

Cell suspensions (approximately 1 million cells per sample) were centrifuged at 500 x g for 5 minutes. The supernatant was aspirated, and the cell pellets were gently resuspended in DAPI staining solution. The samples were incubated at room temperature for 15 minutes. To remove residual glycerol from the DAPI solution, the cells were washed with PBS, centrifuged, and resuspended in fresh PBS prior to acquisition.

Data acquisition was performed using a CytoFLEX flow cytometer. Forward scatter (FSC) analysis, specifically comparing FSC-Area (FSC-A) to FSC-Height (FSC-H), was utilized to evaluate cell size and complexity, as well as to exclude doublets and debris from the analysis. DAPI fluorescence intensity was measured on a linear scale using the N450 filter. All flow cytometry data were analyzed using CytExpert software.

### Library Preparation and Sequencing

#### Capped Small (cs)RNA-seq

csRNA-seq was performed as previously described (V. 5.09, Duttke et al. 2019; Meyer et al. 2026). For each sample, an initial input of 2-10 µg of total RNA was utilized. Small RNA fractions (approximately 20 to 60 nucleotides in length) were isolated via 15% denaturing polyacrylamide gel electrophoresis (UREA-PAGE). Prior to enrichment, 10% of the sample was set aside to serve as a standard small RNA (sRNA-seq) input control. To enrich for 5’-capped transcripts, the remaining RNA underwent a one-hour treatment with Terminator 5’-Phosphate-Dependent Exonuclease (Lucigen), which selectively targets and degrades monophosphorylated RNA species. The enriched RNA was subsequently dephosphorylated for a total of 90 minutes using QuickCIP (NEB). To maximize miRNA dephosphorylation, this incubation incorporated a brief thermal spike (75°C for 15 seconds) at the 60-minute mark, followed immediately by rapid cooling on ice. Next, both the enriched csRNA and the reserved sRNA input controls were treated with RNA 5’ Pyrophosphohydrolase (RppH; NEB) to cleave 5’ caps and other pyrophosphates, generating the 5’ monophosphorylated ends necessary for downstream adapter ligation. Final libraries were constructed using the NEBNext Small RNA Library Prep Kit (NEB) with modifications detailed previously (Hetzel et al. 2016) and 9 - 11 amplification cycles. Sequencing was performed on an Illumina NextSeq 2000 instrument in a single-end 75 bp (SE75) configuration.

#### 5′ Single-Cell RNA Sequencing

For preparation of the single cell 5’ gene expression libraries, the 10xGenomics Chromium GEM-X Single Cell 5’ v3 reagent kits (10xGenomics, PN-1000695) were used according to manufacturer’s recommendations. This approach takes advantage of oligonucleotides anchored on gel beads designed to capture the 5’ end of full-length cDNA, rather than capture of the polyA tail. Briefly, for samples in this study, 10,000 cells per sample were targeted for capture with GEM-X 5’ gel beads so that the resulting gel beads in emulsion (GEMs) contained a single cell with a single bead. Within the GEMs, through reverse transcription and template switching, the 10x barcode was then added to the full-length cDNA, maintaining single-cell resolution. At this point the emulsions were broken and the sample processed in bulk for cDNA amplification and sample indexing prior to sequencing. To accurately capture TSS on Read 1, all 10x Genomics 5’ single-cell libraries were sequenced using a paired-end 150 bp (PE150 / 2×150) configuration. The eHAP libraries were sequenced to a target depth of 350 million read pairs total for the two replicates, while the F1 hybrid BMDM libraries were sequenced to a depth of 500 million reads for the three replicates using a 300-cycle kit.

### Bioinformatic Analysis

Publicly available csRNA-seq datasets used in this study were obtained from GEO under the following accession numbers: *Arabidopsis thaliana* and fruit fly: GSE233927 (McDonald et al. 2024b), Yeast: GSE179468 (Duttke et al. 2022), mouse and human K562 cell line: GSE135498 (Duttke et al. 2019), Bison: GSE267848 (McDonald et al. 2024a), human WBC: GSE221065(Lam et al. 2023). 5’ Single-cell RNA sequencing data for mouse peripheral blood mononuclear cells (PBMCs, BALB/c male mice) was obtained from the 10x Genomics dataset repository (https://www.10xgenomics.com/datasets/pbm-cs-from-bal-bc-mice-5-gene-expression-1-standard-3-0-0). Reference genome assemblies were GRCh38/hg38 (human), mm10 (mouse), R64-1-1 (*S. cerevisiae*; GCA_000146045.2), TAIR10 (*A. thaliana*; GCA_000001735.1), dm6 (*D. melanogaster*), and Bison_UMD1.0 (*B. bison*; GCA_000754665.1) For csRNAseq, both the csRNAseq reads and total small RNA-seq input reads were trimmed of adapter sequences using HOMER2 (homerTools trim −3 AGATCGGAAGAGCACACGTCT -mis 2 -minMatchLength 4 -min 20 -max 58). Trimmed reads were aligned to the appropriate reference genomes using STAR (v.2.7.11b, Dobin et al. 2013) using the following parameters: STAR --genomeDir [STAR_index] --runThreadN 24 --readFilesIn [trimmed_read] --outFileNamePrefix [output_sam] --outSAMstrandField intronMotif --outMultimapperOrder Random --outSAMmultNmax 1 --outFilterMultimapNmax 10000 --limitOutSAMoneReadBytes 10000000. In addition, reads with spliced or soft-clipped alignments were discarded.

For 5’ single-cell RNA-seq datasets, raw sequencing reads were demultiplexed and processed using the Cell Ranger pipeline (v.8.0.1) cellranger count against the matched reference genome to generate filtered feature-barcode matrices and aligned BAM files.

Using the filtered cell barcodes identified by the Cell Ranger pipeline (Zheng et al. 2017), we were able to assign reads to cells. PCR duplicates were removed, and processing was restricted to Read 1 alignments which contain the TSS (samtools view -f 64 -F 1284) carrying valid cell barcode tags. The filtered alignments, sorted by cell barcode (-t CB), were subsequently split into individual per-cell BAM files using a custom Python script utilizing the pysam library, ensuring that only barcodes present in the filtered set were retained.

To generate genome browser shots for individual cells, single-cell quality control and filtering metrics were first computed using Scanpy from the Cell Ranger filtered expression matrices. Cells were ranked by the number of detected genes and the top 1% of cells were excluded to mitigate potential doublet artifacts. From the filtered distribution, the top 50 cells with the highest expression complexity were selected. For these top-expressing cells, tag directories were constructed using HOMER2 makeTagDirectory [TagDirPath] [bam_file] -genome [genome] -checkGC -fragLength given, and genome browser files were generated from those tag directories.

### F1 Hybrid Allele-Specific Alignment

To assign reads to the C57BL/6J (C57) or SPRET/EiJ (SPRET) allele, we used the reconstructed SPRET genome from Link et al. (2018), in which SPRET variants (SNPs and small indels) are inserted into the mm10 reference. Using the Cell Ranger Count pipeline, 5′ single-cell RNA-seq reads were aligned separately to the C57 (mm10) and SPRET genomes. For each genome, alignments were filtered with samtools to retain uniquely mapped reads (MAPQ = 255) with no mismatches (nM tag = 0). Reads were then assigned as follows: reads passing the filters in only the C57 alignment were C57-specific, reads passing only in the SPRET alignment were SPRET-specific, and reads passing in both were categorized as ambiguous and excluded from downstream allele-specific analyses. SPRET-specific alignments were converted to mm10 coordinates with MMARGE (v1.0; MMARGE.pl shift) using the SPRETEIJ mutation files for mm10 (Link et al. 2018). TSSs were then called from the allele-specific alignments using SCAFE.

### TSS Calling

TSSs from 5’ single-cell RNA-seq datasets were identified using SCAFE (Single Cell Analysis of Functional Expression). A custom reference genome was first prepared using scafe.tool.cm.prep_genome with the GENCODE v44 annotation GTF and UCSC hg38 reference genome FASTA. ENCODE version 4 candidate cis-regulatory elements (https://downloads.wenglab.org/Registry-V4/GRCh38-cCREs.bed) were used as the input for --mask_bed_path to define regions of interest and filter out non-informative or repetitive genomic regions during CTSS counting. Genome prep was not needed for mm10 as it was already present in the SCAFE software.

5’ single-cell TSS identification was executed using scafe.workflow.sc.solo. To ensure robust model training when utilizing a custom build, the --training_signal_path parameter was designated using the “True” TSS region set (TSS_flank_0.bed.gz, with 0 bp padding around known reference gene TSSs) generated during the genome preparation step. This trained SCAFE’s internal logistic regression model to distinguish genuine transcription start sites from background noise. Single-cell profiles across biological replicates were also combined using the scafe.workflow.cm.aggregate workflow.

For bulk csRNA-seq datasets, peaks corresponding to significant transcription initiation activity from one or more individual TSSs on the same strand in a region were identified using HOMER2 (findcsRNATSS.pl [tagdir_csRNA] -i [tagdir_sRNA] -o [TSR_output] -genome hg38 -ntagThreshold 7). Total small RNA-seq input tag directories (-i) served as background controls for normalization.

### Cell-cycle phase assignment

Cell-cycle phase was assigned to every cell with the CellCycleScoring function in Seurat (v5.1.0, R v4.3.1; Hao et al. 2024), using the phase marker gene sets provided with Seurat (cc.genes) and its default settings, which classify each cell as G1, S or G2/M. Cells called G1 were used for all promoter-level analyses. Cells called S or G2/M were used only to compare focus ratios between cell-cycle phases, calculated separately for each phase on the promoters that passed the filters in that phase and compared by Pearson correlation.

### Promoter filtering

Following peak calling for the single-cell datasets, single-cell peaks were intersected with bulk csRNA-seq peaks using bedtools intersect v2.31.1 (Quinlan and Hall 2010) with strand-specific matching (-s). This kept only peaks supported by bulk csRNA-seq. Downstream analyses were restricted to this set of high-confidence promoter windows validated by the bulk csRNA-seq.

To ensure high-confidence analysis, specific filtering thresholds were applied to single-cell promoter activity: for eHAP and F1 hybrid BMDM datasets, analysis was restricted to promoters supported by at least 10 reads in at least each of 10 individual cells. For mouse PBMC analysis, only the promoters in sex chromosomes were analyzed to prevent ambiguity from bi-allelic autosomes, and at least 5 reads supporting each promoter analyzed was required. To ensure high-confidence analysis, specific filtering thresholds were applied to single-cell promoter activity. For eHAP and F1 hybrid BMDM datasets, only G1 cells were used and a promoter was retained only if at least 10 G1 cells each contained at least 10 UMIs within the promoter window (UMIs summed across all TSS positions of the promoter). When the per-cell UMI minimum was varied, the requirement of 10 qualifying cells was kept fixed. For mouse PBMC analysis, only promoters on the sex chromosomes (chrX and chrY) were analyzed to prevent ambiguity from bi-allelic autosomes in these male mice, and a promoter was retained if at least 5 G1 cells each contained at least 5 UMIs within the promoter window.

Pseudo-bulk profiles pool the UMIs from qualified cells. Single-cell metrics were calculated per qualified cells (meeting the filtering thresholds) and averaged across cells.

### Focus Ratio (FR)

To quantify how focused or dispersed initiation is at each promoter, we calculated Focus Ratio for each transcription start region (TSR) on the bulk and single-cell TSS distribution across positions within the promoter window (Heinz et al. 2010).

FR is the fraction of reads in a narrow window around the main TSS (±5 bp) relative to the reads in a broader window (±75 bp).

FR = (reads within ±5 bp of the main TSS) / (reads within ±75 bp of the main TSS)

where the main TSS is the position with the highest read count in the TSR. FR ranges from 0 to 1, with values near 1 indicating focused initiation (most reads at or near one position) and values near 0 indicating dispersed initiation.

### Simulations

To distinguish whether dispersed promoter profiles observed at the bulk level reflect true intra-cellular dispersion (Model 1) or inter-cellular transcriptional heterogeneity (Model 2), considering that potential technical artifacts can arise from sparse single-cell UMI sampling depth, we developed a computational simulation framework from the real cell-by-TSS UMI matrix, preserving each promoter’s bulk (pooled) TSS distribution and the exact UMI depth of every real cell at that promoter and differing from the real cells only in how the cell’s UMIs are distributed across the promoter window. Only promoters that passed the coverage filters described above were evaluated.

#### Model 1 (true intra-cellular dispersion)

For each qualifying promoter, a shared bulk probability distribution (*p_bulk*) was reconstructed from aggregated single-cell read counts across the promoter region window. Individual cells were simulated by drawing UMIs from *p_bulk* via a multinomial distribution matching each cell’s real total UMI count. This models a scenario where every single cell inherently utilizes multiple transcription start sites mirroring the overall bulk shape. This yields simulated cells whose only deviation from the bulk shape is stochastic sampling at the cell’s real sequencing depth.

#### Model 2 (inter-cellular heterogeneity)

Model 2 assumes each cell uses only one of two mutually exclusive sets of start sites. For each promoter, modes of the pooled profile were identified with scipy.signal.find_peaks (minimum peak spacing 10 bp; minimum prominence of 2 UMIs or 5% of the tallest position, whichever was larger). The position of minimum pooled UMI density between the two tallest modes (the “valley”) was taken as the boundary between the two sets; if the pooled profile had a single mode, the boundary was placed at the median of the pooled profile. Two cell-state distributions were derived from p_bulk: State 1 retains only positions upstream of the boundary, and State 2 only positions from the boundary onward, each renormalized to sum to one. Each real cell was assigned to State 1 or State 2 with a probability equal to the fraction of pooled UMIs on that side of the boundary, and its observed UMI total was drawn from a multinomial using that state’s distribution. Because the states are the two parts of the bulk distribution, the pooled simulated cells approximately reproduce the bulk profile, while individual cells are strictly confined to one side of the boundary.

#### Per-cell distance metric and heterogeneity score

For each cell, the UMI counts across the promoter window were normalized to a probability distribution, p_cell. We computed the one-dimensional Earth Mover’s (Wasserstein-1) distance (EMD) between p_cell and the pooled profile p_bulk of all qualified cells at that promoter, using TSS positions in bp as the coordinate space (calculated from the cumulative distributions, weighting each interval by the distance in bp between adjacent TSS positions). The distance is in units of bp, i.e. the average distance UMIs would need to move to convert the cell’s profile into the pooled profile. The heterogeneity score of a promoter was the mean of this distance across its qualified cells.

#### Permutation null and EMD score

To test whether the heterogeneity score exceeds that expected if all cells draw from the same profile (Model 1), TSS identities were permuted among the UMIs of each promoter, preserving each cell’s total UMI count and each position’s total UMI count, and the score was recalculated for every permutation. Each promoter was permuted at least 1,000 times; permutation continued until 20 permuted scores equalled or exceeded the observed score or a maximum of 20,000 permutations was reached. The EMD score of a promoter is the z-score z = (observed score − mean of the permuted scores) / SD of the permuted scores. Empirical p-values were calculated as (1 + number of permuted scores ≥ observed) / (1 + number of permutations) and adjusted across promoters with the Benjamini–Hochberg procedure.

#### Simulated promoters

For every real promoter, 50 datasets were simulated under Model 1 and under Model 2, using the promoter’s real per-cell UMI depths and pooled profile. Each simulated dataset was scored and converted to a z-score in the same way as the real data, using 100 permutations of the simulated dataset itself.

#### Classification of promoters

Two cut-offs were derived from the z-scores of all simulated dispersed promoters: the 95th percentile of the Model 1 simulations (Model 1 cut-off) and the 5th percentile of the Model 2 simulations (Model 2 cut-off). A real dispersed promoter was classified as Model 1 if its z-score was at or below the Model 1 cut-off, as Model 2 if it was at or above the Model 2 cut-off, and as Intermediate otherwise. The analysis was repeated across minimum thresholds of 3 to 25 UMIs per cell, with both cut-offs recomputed at each threshold; the main analysis used a minimum of 10 UMIs per cell.

All analyses were performed in Python using pandas, NumPy, and SciPy, and visualized using matplotlib and seaborn.

### Pair-level linkage analysis

To test whether using one TSS in a cell informs the use of another TSS in the same cell, we analyzed pairs of TSS positions within each dispersed promoter (bulk focus ratio ≤ 0.8), using G1 cells with ≥ 10 UMIs in the promoter and promoters with ≥ 10 such cells. For each pair, linkage was measured as pointwise mutual information (PMI) of the presence or absence (≥ 1 UMI) of the two positions across cells: PMI = log₂[(J + 0.5) / (m₁m₂/n + 0.5)]. Here J is the number of cells using both positions, m₁ and m₂ are the numbers of cells using each position, and n is the number of cells. Because cells with more UMIs detect more positions, PMI is above zero even without linkage. We therefore compared each observed PMI with PMI after shuffling UMIs among the cells of the same promoter (1,000 shuffles), which keeps each cell’s UMI count and each position’s total. Linkage of a pair was expressed as ΔPMI = observed PMI − mean PMI across shuffles, where positive values mean the two positions are used together more often than expected and negative values mean they are used in different cells. The pair was also standardized as z = ΔPMI / SD of PMI across shuffles. The pair p-value was a two-sided empirical value, (1 + number of shuffles with |shuffled ΔPMI| ≥ |observed ΔPMI|) / (1 + number of shuffles). Only pairs in which both positions were used and unused in ≥ 3 cells were tested, and promoters with fewer than 5 such pairs were excluded. Promoter-level linkage was the mean squared z-score of its pairs (z = ΔPMI / SD of shuffled PMI, capped at 5), with a p-value from the same statistic calculated on the shuffles, so that positive and negative linkage both count and no single pair dominated.

We report the percentage of tested pairs and of promoters with p < 0.05, where 5% is expected by chance. Because pairs from one promoter share cells, 95% confidence intervals were obtained by bootstrapping promoters (1,000 resamples for the percentages and 500 for the distance curve). To relate linkage to distance, pairs were binned by the distance between the two TSS positions (1, 2, 3–4, 5–8, 9–16, 17–32, 33–64 and > 64 nt). Mean ΔPMI was calculated within each promoter and bin and then averaged across promoters, and bins with fewer than 5 promoters were omitted.

As references, Model 1 (no linkage) and Model 2 (each cell commits to one side of the valley between the two most-used TSS regions) datasets were simulated from the real per-cell UMI depths and pooled profiles of 40 randomly chosen dispersed promoters per dataset, with 3 simulated datasets per promoter and analyzed identically.

